# PSMD7 Couples c-Myc Stabilization to Telomerase Activation in Breast Cancer

**DOI:** 10.64898/2026.12.26.776834

**Authors:** Shruti Bandyopadhyaya, Kavya P. R, Janvi Patel, Akila O. B, Harsha S, Shashank Tripathi, Ekta Tripathi

**Affiliations:** Department of Biotechnology, Faculty of Natural Sciences, M.S. Ramaiah University of Applied Sciences, Bengaluru-560054, Karnataka, India; Centre for Infectious Disease Research, Department of Microbiology and Cell Biology, Indian Institute of Science, Bengaluru-560012, Karnataka, India

**Keywords:** Deubiquitinases, Breast cancer, PSMD7, telomerase, hTERT, c-Myc, Chemoresistance

## Abstract

Telomerase activation is a hallmark of cancer and is primarily driven by increased expression of human telomerase reverse transcriptase (hTERT). Although a few studies have reported ubiquitination-dependent regulation of hTERT, the contribution of deubiquitinating enzymes (DUBs) to telomerase regulation remains poorly understood. Here, we identify PSMD7 (Proteasome 26S Subunit, Non-ATPase 7), a proteasome lid subunit of the DUB family, as a novel positive regulator of hTERT expression and telomerase activity in breast cancer.

Using an integrated approach combining bioinformatic analysis of breast cancer datasets with a CRISPR-Cas9-based functional screen employing an hTERT promoter reporter, we identified PSMD7 as a candidate DUB regulating telomerase. Overexpression of PSMD7 in MDA-MB-231 breast cancer cells significantly increased hTERT expression and telomerase activity, whereas PSMD7 depletion suppressed both. Consistent with these effects, PSMD7 promoted breast cancer cell proliferation, migration, and invasion, while its depletion markedly impaired these oncogenic phenotypes.

Mechanistically, PSMD7 regulated hTERT indirectly through the transcription factor c-Myc. PSMD7 physically interacted with c-Myc and enhanced its stability by reducing its ubiquitination and subsequent proteasomal degradation. Mutation of the c-Myc-binding E-box elements in the hTERT promoter, or pharmacological inhibition of c-Myc, reduced hTERT promoter activity and expression, supporting c-Myc as a key downstream effector of PSMD7. Consistent with this, re-expression of c-Myc in PSMD7-depleted cells partially rescued the proliferation defect and hTERT expression.

Importantly, PSMD7 depletion sensitized breast cancer cells to doxorubicin, reducing the IC₅₀ three-to-four-fold relative to control cells, and re-expression of c-Myc partially restored drug-resistant, indicating that the PSMD7-c-Myc axis contributes to chemoresistance. Collectively, our findings identify a previously unrecognized PSMD7-c-Myc-hTERT regulatory axis that promotes telomerase activation, breast cancer cell progression, and doxorubicin resistance. These results position PSMD7 as a novel regulator of telomerase and a potential therapeutic target in breast cancer.

## Introduction

Breast cancer remains one of the most common cancers worldwide and a leading cause of cancer-related mortality among women (1). The ubiquitin-proteasome system (UPS) is central to protein homeostasis and is implicated in many cancers, including breast cancer. By tagging substrates with ubiquitin for degradation by the 26S proteasome, the UPS controls processes such as cell-cycle progression, apoptosis, and the DNA damage response, which makes it an attractive target for cancer therapy (2). Deubiquitinating enzymes (DUBs) counteract this process by removing ubiquitin from substrates, thereby influencing tumor initiation and progression (2,3). Several DUBs are dysregulated in cancer and contribute to proliferation, invasion, metastasis, and therapy resistance, making them promising therapeutic targets in breast cancer (2,4).

Telomerase is a ribonucleoprotein enzyme complex that maintains telomere length and chromosomal stability by adding telomeric repeats to chromosome ends. It comprises the telomerase RNA component (TERC) and the catalytic subunit, human telomerase reverse transcriptase (hTERT). hTERT is the rate-limiting determinant of telomerase activity and is tightly regulated at the transcriptional, epigenetic, post-transcriptional, and post-translational levels (5). In most normal somatic cells, hTERT is repressed, so telomeres shorten with each division, eventually triggering senescence or apoptosis. In contrast, approximately 85-90% of human cancers reactivate telomerase by upregulating hTERT, which enables continuous telomere maintenance and unlimited proliferative potential (6). Oncogenic transcription factors such as c-Myc, NF-κB, and β-catenin activate hTERT transcription, whereas tumor suppressors such as p53 and WT1 repress it (6,7). Post-translational modifications, including phosphorylation and ubiquitination, further modulate hTERT stability, localization, and activity (8–11). Given its central role in cancer cell immortality, hTERT is an attractive therapeutic target (5,12).

PSMD7 (proteasome 26S subunit, non-ATPase 7) is a component of the 19S regulatory particle lid that contributes to the recognition and processing of ubiquitinated proteins (13,14). Aberrant PSMD7 expression has been reported in several malignancies, including breast, esophageal squamous cell, gastric, and lung cancers, where high expression is often associated with enhanced tumor growth, metastasis, and poor prognosis. PSMD7 has been linked to tumorigenesis through effects on proteins involved in cell-cycle progression, apoptosis, DNA damage repair, and oncogenic signaling (15–18).

Although a few studies have described ubiquitination of hTERT (9–11), and the DUB USP7 has been linked to the shelterin component TPP1 (19), whether DUBs regulate hTERT expression and telomerase activity remains largely unexplored. Here, we combined bioinformatic analysis with a CRISPR-Cas9 screen using an hTERT promoter reporter to identify PSMD7 as a positive regulator of hTERT expression and telomerase activity in breast cancer cells. We show that PSMD7 acts through c-Myc, a well-established transcriptional activator of hTERT, by interacting with c-Myc and reducing its ubiquitination and degradation. We further show that PSMD7 supports breast cancer cell proliferation, migration, and invasion, and that re-expression of c-Myc in PSMD7-depleted cells rescues the proliferation defect, supporting c-Myc as a functional downstream effector. In addition, PSMD7 depletion sensitizes cells to doxorubicin, and this sensitization is partially reversed by c-Myc re-expression, indicating that the PSMD7-c-Myc axis contributes to chemoresistance. These findings uncover a PSMD7-c-Myc-hTERT axis in breast cancer and highlight PSMD7 as a potential therapeutic target in telomerase-driven malignancies.

## Materials and Methods

### Cell Lines and Culture Conditions

MCF-7 and MDA-MB-231 human breast cancer cells were cultured in DMEM supplemented with 10% fetal bovine serum (FBS) and 1% penicillin–streptomycin (Pen/Strep). MCF-10A cells were maintained in DMEM/F12 supplemented with 5% horse serum, 20 ng/mL epidermal growth factor (EGF), 0.5 µg/mL hydrocortisone, 10 µg/mL insulin, and 1% Pen/Strep. HEK293T cells, used for lentiviral production, were cultured in DMEM supplemented with 10% FBS. All cell lines were maintained at 37 °C in a humidified atmosphere containing 5% CO₂.

### Plasmids

The hTERT promoter-luciferase reporter plasmid containing ∼1.3 kb of the human hTERT promoter (including 48 bp downstream of the transcription start site, TSS) was a kind gift from Dr. Shantanu Chaudhary (IGIB, India). E-box mutant reporters (Mut1, −165 bp; Mut2, +44 bp; each with a mutated canonical c-Myc-binding site) were generated by site-directed mutagenesis and verified by Sanger sequencing. The mutagenesis primers are provided in Supplementary Table 1. Flag-HA-PSMD7 (#22558) and pcDNA3-cMyc (#16011) were obtained from Addgene.

### sgRNA design and cloning

sgRNAs targeting 12 candidate DUB genes (three per gene, targeting coding exons) were designed using the GUIDES tool (http://guides.sanjanalab.org/#/). Oligonucleotides were phosphorylated, annealed, and ligated into BsmBI-digested lentiCRISPRv2 (Addgene #52961) following the published protocol (20). Clones were transformed into DH5α cells, screened by colony PCR, and verified by Sanger sequencing with the U6 primer. A non-targeting sgRNA (NTC) served as control. All sgRNA sequences are provided in Supplementary Table 2.

### Generation of PSMD7-Overexpressing and -Knockdown Cell Lines

MDA-MB-231 cells were transfected with Flag-PSMD7 using Lipofectamine 3000 (Thermo Fisher #L3000015) and selected with puromycin (Sigma #P8833; 500 ng/mL) for 3 days, then maintained in 200 ng/mL puromycin. For PSMD7 depletion, lentivirus carrying PSMD7-targeting gRNA1, gRNA2, gRNA3, or NTC was produced in HEK293T cells and used to transduce MDA-MB-231 cells, followed by puromycin selection for 3 days. Overexpression and depletion were confirmed by qPCR and Western blot.

For rescue experiments, PSMD7-depleted cells were transfected with pcDNA3-cMyc or empty vector followed by qPCR, proliferation and sensitivity assays.

### qPCR Analysis

RNA was isolated with the RNeasy Mini Kit (Qiagen #74104), and 1 µg was reverse transcribed using the iScript cDNA Synthesis Kit (Bio-Rad #1708891). qPCR used iTaq Universal SYBR Green Supermix (Bio-Rad #1725120) with 100 ng cDNA per reaction. Expression was calculated by the ΔΔCt method relative to GAPDH. Primers sequences are provided in Supplementary Table 3.

### hTERT Promoter reporter Assay

For the screen, MDA-MB-231 cells transduced with individual DUB-targeting gRNAs and selected with puromycin were transfected with the hTERT promoter reporter (Renilla luciferase) and a pGL4 firefly luciferase control plasmid. Luciferase activity was measured 48 h later using Dual Luciferase Assay Kit (Promega) on a Tecan plate reader. The hTERT reporter signal was normalized to the control luciferase signal from the same well and expressed relative to the corresponding control.

For E-box analysis, PSMD7-overexpressing cells were transfected with wild-type or E-box-mutant reporter and assayed at 48 h.

For pharmacological experiments, cells were treated 6 h after transfection with the c-Myc inhibitor (HY-12702-10058-F4; MedChem Express) or PR-619 (SML0430, Sigma) for indicated time periods.

### Telomerase activity (qTRAP)

Telomerase activity was measured using TRAP assay as described (21). Briefly, cells were lysed in CHAPS buffer, and protein was quantified by BCA assay. Equal protein amounts were incubated with TS primer to allow telomerase-mediated extension, followed by SYBR Green real-time PCR with TS and ACX primers. Relative telomerase activity was calculated from Ct values and normalized to control.

### Cell Proliferation Assay

PSMD7-overexpressing and -knockdown MDA-MB-231 cells were seeded in 384-well plates, and proliferation was measured at 48 and 72 hours using CellTiter-Glo (Promega #G7570). Raw luminescence values were normalized to the appropriate control samples.

### Transwell Migration and Invasion Assays

Cells in serum-free DMEM (200 µL) were seeded into 8 µm Transwell inserts in a 24 well plate, uncoated for migration or Matrigel-coated (200 µg/mL; Corning #356234) for invasion. The lower chamber contained 600 µL DMEM with 10% FBS. After 24 h, non-migrated cells were removed, and migrated cells were labeled with 4 µM Calcein AM (Sigma #206700) and quantified by fluorescence (485/530 nm). Values were normalized to control.

### Western Blotting

Cells were lysed in RIPA buffer with protease and phosphatase inhibitors, and protein was quantified by BCA assay. Proteins were resolved by SDS-PAGE, transferred to PVDF, blocked in 5% BSA/TBST, and probed overnight at 4 °C with antibodies against PSMD7 (Invitrogen PA5-118213, 1:1000), hTERT (Abclonal A4774, 1:1000), c-Myc (CST 5605S, 1:1000), FLAG (Sigma F3165, 1:1000), PSMD14 (CST 4197T, 1:1000) and GAPDH (CST 2118S, 1:5000), followed by HRP-conjugated anti-rabbit (CST 7074S) or anti-mouse (CST 7076S) secondary antibodies (1:5000). Blots were developed with Immobilon ECL Ultra (Sigma #WBULS0500) and imaged on an ImageQuant system. Band intensities were quantified by Image J and normalized to GAPDH.

### Cycloheximide Chase Assay

To assess c-Myc protein stability, cells were treated with 50 µM cycloheximide (CHX) to inhibit de novo protein synthesis. Cells were harvested at 0, 4 and 16hrs and subjected to Western blot analysis as described above. For proteasome inhibition studies, cells were treated with MG132 (10 µM) for 16 hours and subsequently processed for Western blotting.

### Co-Immunoprecipitation (Co-IP)

Cells were lysed in ice-cold TNE buffer (50 mM Tris-HCl pH 7.4, 150 mM NaCl, 1 mM EDTA, 0.5% NP-40 with protease inhibitors (Sigma #P8340) and 4mM N-ethylmaleimide (NEM). Lysates were precleared with Protein A/G agarose (Thermo #20421), incubated overnight at 4 °C with anti-FLAG antibody, and captured with fresh beads for 2 h. Beads were washed in TNE buffer, and bound proteins were eluted in SDS loading buffer and immunoblotted for FLAG, PSMD7, c-Myc, and GAPDH. For ubiquitination, lysates were incubated with c-Myc antibody and blots were probed with anti-ubiquitin antibody (CST #3936).

### Drug Sensitivity Assay

Cells were seeded in 384-well plates and treated 24 h later with doxorubicin (Sigma #D1515). Doxorubicin was prepared as a 10-point, three-fold serial dilution in DMSO, starting at 100 µM. Cell viability was assessed after 48 h of treatment using the CellTiter-Glo luminescent assay. Dose-response curves and IC₅₀ values were generated in GraphPad Prism.

### Statistical analysis

Data are presented mean ± SEM from three independent biological experiments, each with two technical replicates. Groups were compared by two-tailed unpaired or paired t-tests or one-way ANOVA using GraphPad Prism. p < 0.05 was considered significant.

## RESULTS

### 1. Identification of a Deubiquitinase Regulating hTERT Expression

Although a few studies have described ubiquitination-dependent regulation of hTERT, the catalytic subunit of telomerase, the contribution of deubiquitinating enzymes (DUBs) to hTERT expression and activity remains largely unexplored. To test whether DUBs contribute to telomerase regulation, we treated MDA-MB-231 breast cancer cells carrying an hTERT promoter-driven luciferase reporter with PR-619, a broad-spectrum DUB inhibitor (22). PR-619 reduced both hTERT promoter activity and hTERT mRNA levels in a dose-dependent manner (Supplementary Fig. 1A and 1B). These findings suggest that DUB activity contributes to hTERT expression in breast cancer cells.

To identify the DUBs involved, we analyzed the TCGA PanCancer Atlas Breast Invasive Carcinoma dataset (23) using cBioPortal and TIMER 2.0. This analysis identified 12 DUB genes whose expression correlated significantly with hTERT. Five (COPS6, USP18, USP36, PSMD7, and USP5) were positively correlated, and seven (USP53, USP8, USP47, USP4, USP38, USP30, and USP3) were negatively correlated (Supplementary Fig. 2A).

We next compared the expression of these candidates by qPCR in MDA-MB-231 and MCF-7 cells relative to the non-tumorigenic mammary epithelial line MCF-10A. Of the 12 candidates, only PSMD7 was significantly upregulated in both cell lines (Fig. 1A and 1B), whereas COPS6 was elevated only in MCF-7 cells. Analysis of TCGA-BRCA data showed that PSMD7 expression also varied across PAM50 subtypes, with the highest levels in basal-like tumors, a pattern also seen by Western blot analysis of the breast cancer cell lines (Supplementary Fig. 2B and 2C). Together, these findings point to a possible role for PSMD7 in telomerase regulation in breast cancer.

**Figure 1:**
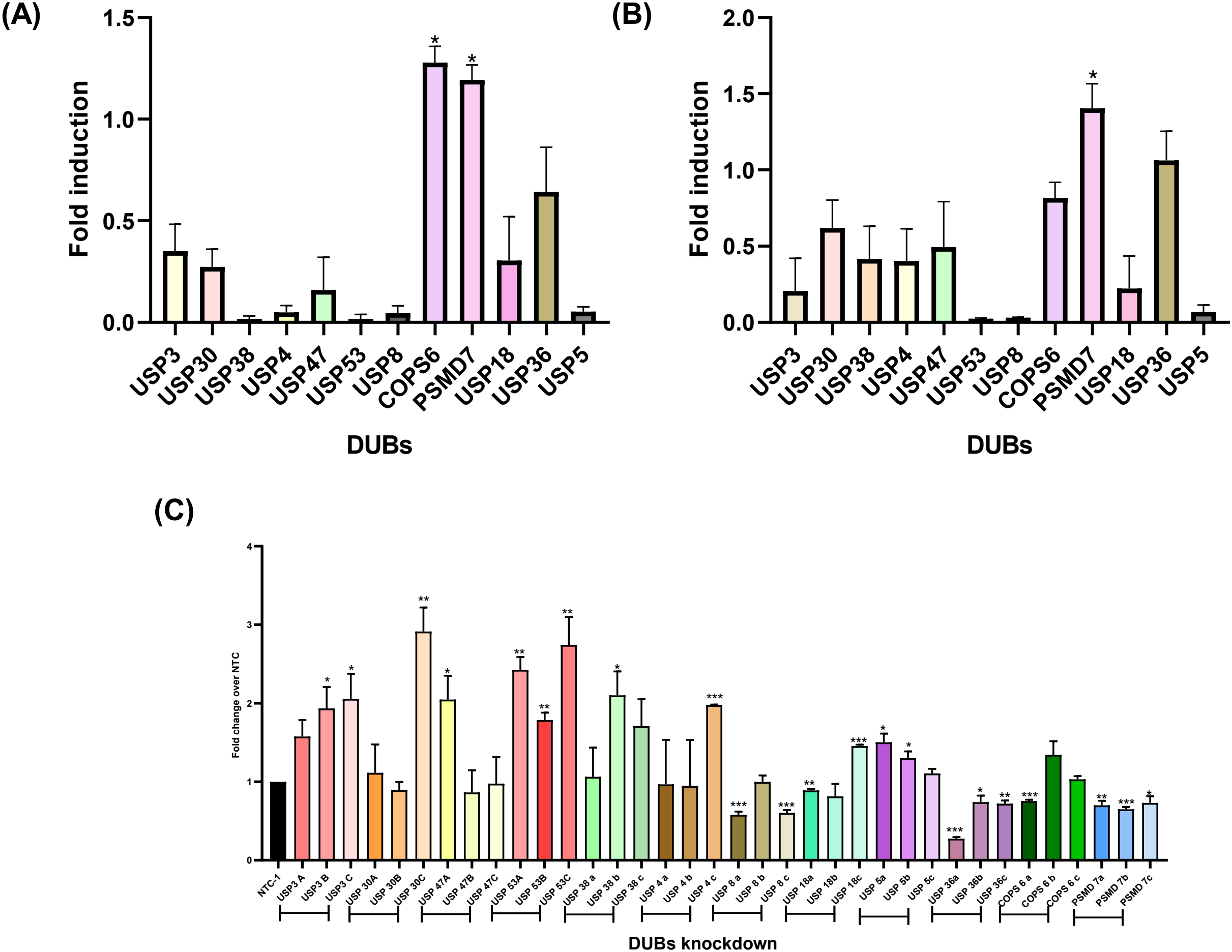
Screening and Validation of Candidate DUB Genes regulating hTERT expression and promoter activity. **(A and B)** qRT-PCR analysis of the expression of 12 candidate DUB genes identified through bioinformatics analysis in (A) MCF-7 and (B) MDA-MB-231 breast cancer cells. Expression levels were normalized to the reference gene (GAPDH) and are presented relative to MCF-10A cells. **(C)** hTERT promoter activity following CRISPR-Cas9-mediated knockdown of the indicated candidate DUBs (3 gRNA for each DUB gene) in MDA-MB-231 cells. Following puromycin selection, cells were transfected with the hTERT promoter-luciferase reporter construct, and luciferase activity was measured using a dual-luciferase reporter assay. Renilla luciferase activity was normalized to firefly luciferase activity and expressed relative to the non-targeting control (NTC). Data are presented as mean ± SEM from three independent biological replicates. Statistical significance: *p < 0.05, **p < 0.01, ***p < 0.001.

To assess functional relevance, we knocked down each of the 12 DUBs using CRISPR-Cas9 with three independent gRNAs per gene and measured hTERT promoter activity. Among the positively correlated genes, knockdown of USP36 and PSMD7 reduced hTERT-luciferase activity with all three gRNAs (Fig. 1C), supporting a role for both in hTERT regulation. Conversely, among the negatively correlated genes, knockdown of USP53 increased luciferase activity with all three gRNAs, and knockdown of USP3 did so with two of three, consistent with their inverse correlation with hTERT in the TCGA data. USP8 was an exception: despite its negative correlation with hTERT, its knockdown decreased luciferase activity with two of three gRNAs. Such discrepancies may reflect the indirect, context-dependent effects of DUBs, which act on many substrates, or differences between tumor tissue and a cell line.

As PSMD7 was both overexpressed in breast cancer cells and required for hTERT promoter activity, we selected it for further mechanistic study.

### 2. PSMD7 positively regulates hTERT Expression and Telomerase Activity in Breast Cancer Cells

To examine the role of PSMD7 in telomerase regulation, we generated stable PSMD7-overexpressing (OE) and PSMD7-knockdown (KD) breast cancer cell lines (MDA-MB-231). Successful overexpression was confirmed at both the mRNA level by qPCR and protein level by Western blotting (Fig. 2A and 2B).

**Figure 2.**
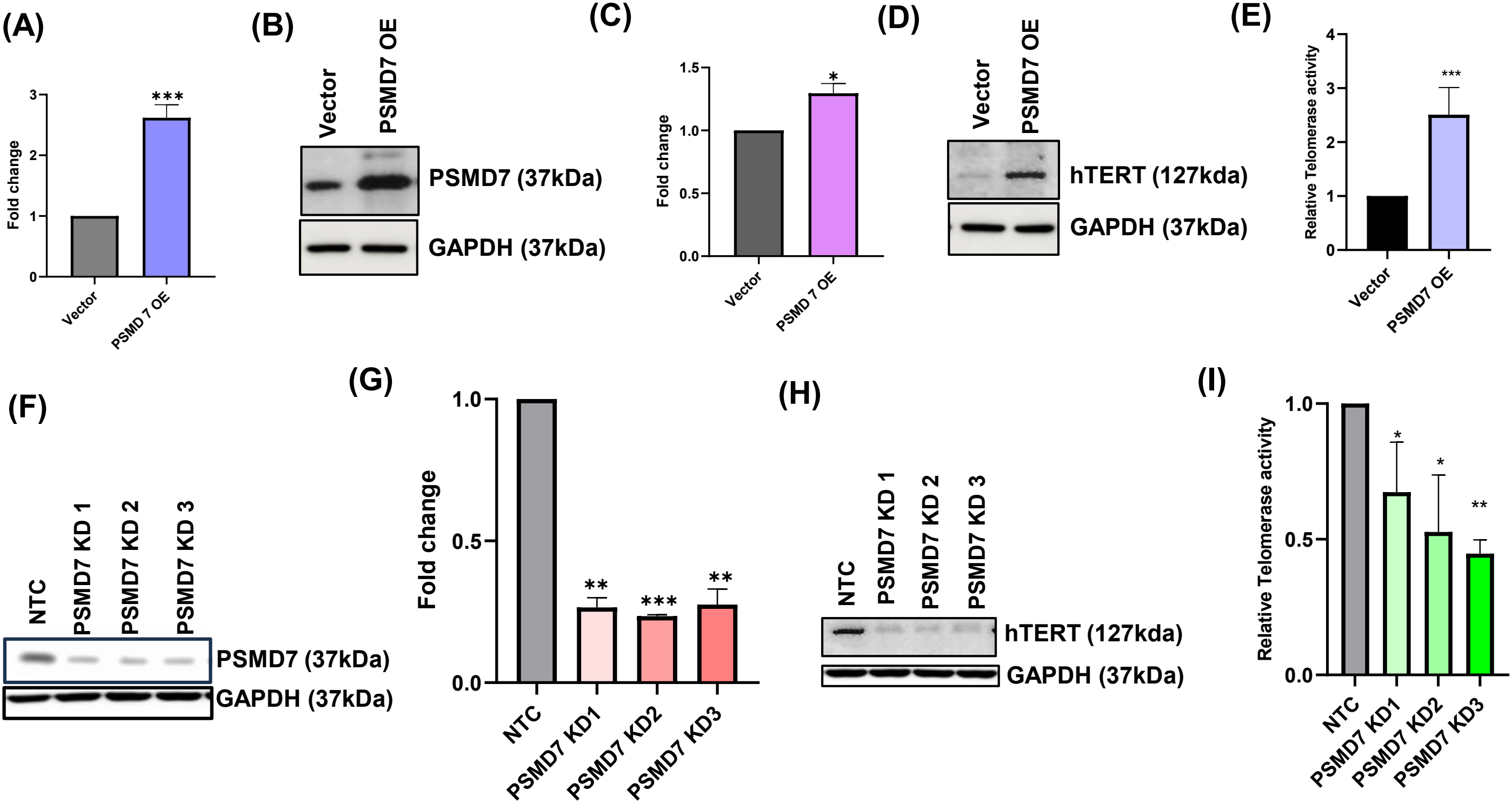
PSMD7 overexpression and knockdown regulate hTERT expression and telomerase activity in breast cancer cells. **(A)** qRT-PCR analysis of PSMD7 expression in PSMD7-overexpressing (OE) MDA-MB-231 cells relative to vector control. **(B)** Western blot analysis confirming PSMD7 overexpression. **(C)** qRT-PCR analysis of hTERT expression in PSMD7-OE cells. **(D)** Western blot analysis of hTERT protein levels in PSMD7-OE cells. **(E)** Telomerase activity in PSMD7-OE cells was assessed using a quantitative PCR-based telomeric repeat amplification protocol (TRAP-qPCR) assay.**(F)** Western blot analysis confirming PSMD7 knockdown in three independent knockdown populations (KD1–KD3) relative to non-targeting control (NTC). **(G)** qRT-PCR analysis of hTERT expression in PSMD7-KD cells. **(H)** Western blot analysis of hTERT protein levels in PSMD7-KD cells. **(I)** Telomerase activity in PSMD7-KD cells measured using the TRAP assay. GAPDH was used as a loading control for Western blot analysis. Data are presented as mean ± SEM from three independent biological replicates. Expression and activity values are normalized to the respective vector or NTC controls. Statistical significance: *p < 0.05, **p < 0.01, ***p < 0.001.

Next, to determine whether PSMD7 modulates telomerase expression, hTERT mRNA and protein levels were examined in the stable overexpression cells. qPCR analysis revealed a significant increase in hTERT transcript levels in PSMD7-OE cells relative to controls (Fig. 2C). Similarly, Western blot analysis demonstrated enhanced hTERT protein expression upon PSMD7 overexpression (Fig. 2D), indicating that PSMD7 positively regulates hTERT expression. Since hTERT expression is closely associated with telomerase activity, we next assessed functional telomerase activity using the Telomere Repeat Amplification Protocol (TRAP) assay. As shown in Fig. 2E, PSMD7 overexpression led to a marked increase in telomerase activity compared with control cells, further supporting a positive role for PSMD7 in telomerase regulation.

We next performed complementary loss-of-function experiments. Stable PSMD7-knockdown (KD) cell lines were generated using three independent CRISPR-Cas9 gRNAs and selected with puromycin. Because the selected cells were maintained as heterogeneous pools rather than single-cell clones, the editing did not result in complete knockout but in partial depletion of PSMD7, which was confirmed by Western blotting (Fig. 2F). Even this partial depletion significantly reduced hTERT mRNA and protein levels (Fig. 2G and 2H) and decreased telomerase activity in the TRAP assay (Fig. 2I). Collectively, these findings identify PSMD7 as a positive regulator of hTERT expression and telomerase activity in breast cancer cells.

### 3. PSMD7 Promotes Proliferation, Migration, and Invasion of Breast Cancer Cells

To assess the functional consequences of PSMD7 expression, we examined its effects on proliferation, migration, and invasion using gain- and loss-of-function approaches. Proliferation was measured with the CellTiter-Glo (CTG) assay at 2 and 3 days. PSMD7-OE cells proliferated significantly faster than vector controls at both time points (Fig. 3A). Furthermore, PSMD7 overexpression increased both migration and invasion of breast cancer cells (Fig. 3B and 3C).

**Figure 3.**
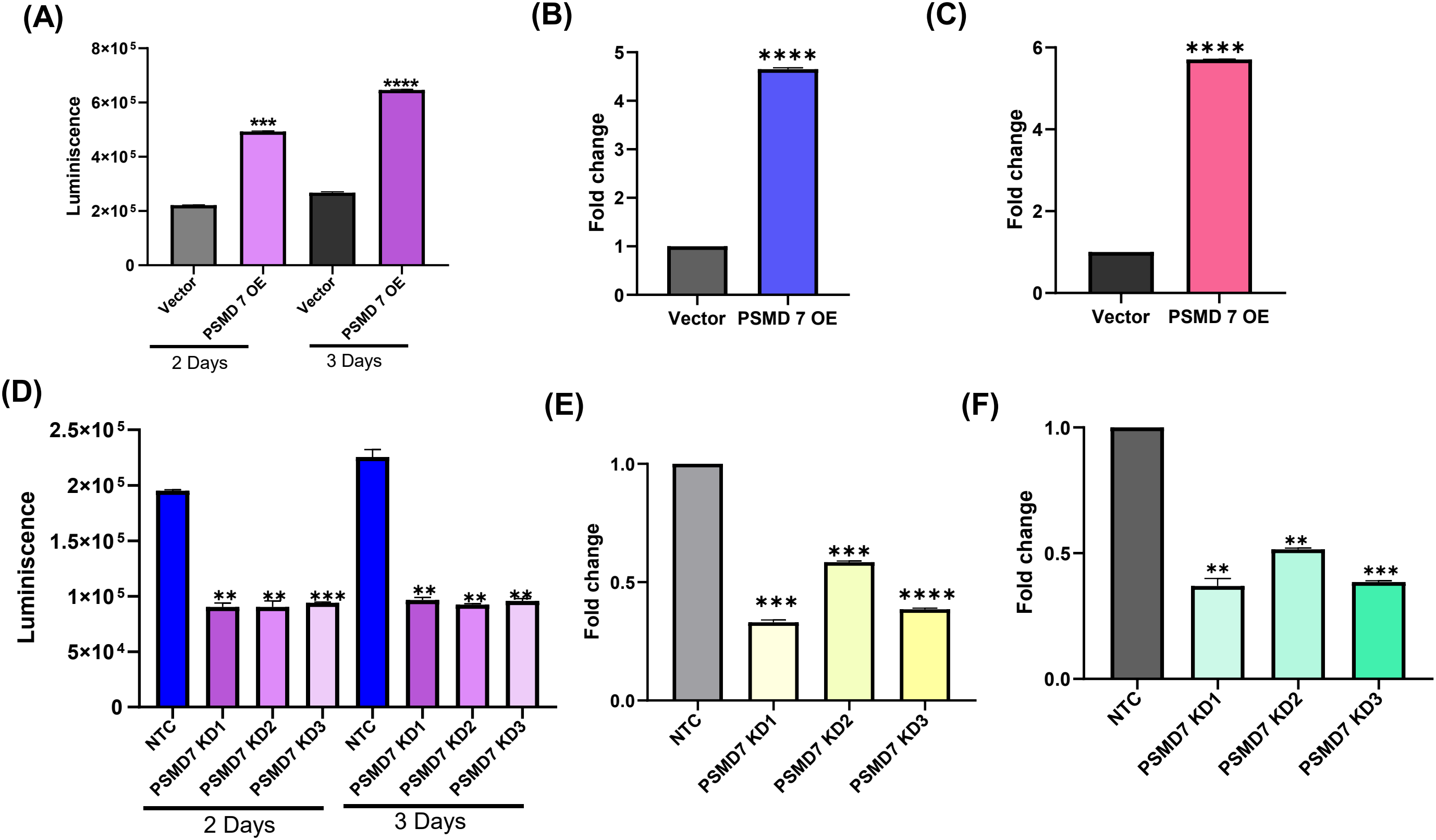
PSMD7 promotes breast cancer cell proliferation, migration and invasion. **(A–C)** Analysis of (A) cellular proliferation, (B) transwell migration and (C)Matrigel based invasion in PSMD7-overexpressing cells compared with vector control. **(D–F)** Analysis of (D) cellular proliferation, (E) migration and (F) invasion in PSMD7-knockdown cells compared with non-targeting control (NTC). Data are presented as mean ± SEM from three independent biological replicates. Statistical significance: *p < 0.05, **p < 0.01, ***p < 0.001, ****p < 0.0001.

Conversely, PSMD7 knockdown significantly reduced proliferation (Fig. 3D), migration and invasion with all three gRNAs (Fig. 3E and 3F). These results indicate that PSMD7 is required for maintaining the proliferative and invasive phenotype of breast cancer cells.

Because telomerase supports cancer cell growth and progression, and PSMD7 positively regulates hTERT expression and telomerase activity (Fig. 2), these findings are consistent with a contribution of hTERT to the aggressive phenotypes that can be driven by PSMD7.

### 4. PSMD7 Stabilizes c-Myc

To understand how PSMD7 regulates telomerase, we first tested whether it interacts directly with hTERT. Co-immunoprecipitation did not detect a PSMD7-hTERT interaction (data not shown). Together with the changes in hTERT levels upon PSMD7 knockdown and overexpression (Fig. 1C, 2C and 2G), this suggests that PSMD7 regulates hTERT indirectly, possibly through a transcription factor.

To identify candidate PSMD7 targets, we examined the PSMD7 interaction network in BioGRID. c-Myc was a reported interactor of PSMD7, whereas hTERT was not (Supplementary Fig. 3A). Since c-Myc is a well-established transcriptional activator of hTERT, it was a strong candidate mediator. Protein-protein docking with MegaDock supported a possible PSMD7-c-Myc interface. The top-ranked model (MEGADOCK score: −44Kcal/mol) placed c-Myc against PSMD7 through PSMD7 residues Val-29, Gln-44, Asp-65 and Lys-180 and c-Myc residues Asp-2, Phe-4, Asn-9, Gln-11 and Glu-293 (Supplementary Fig. 3B).

We next asked whether PSMD7 affects c-Myc levels. c-Myc protein was increased in PSMD7-OE cells and reduced in PSMD7-KD cells (Fig. 4A and 4B), whereas c-Myc mRNA levels remained unchanged (Supplementary Fig. 4A) suggesting that PSMD7 regulates c-Myc expression predominantly at the post-translational level. We then tested whether PSMD7 physically associates with c-Myc. Co-immunoprecipitation of FLAG-tagged PSMD7 pulled down c-Myc, indicating that the two proteins associate (Fig. 4C).

**Figure 4.**
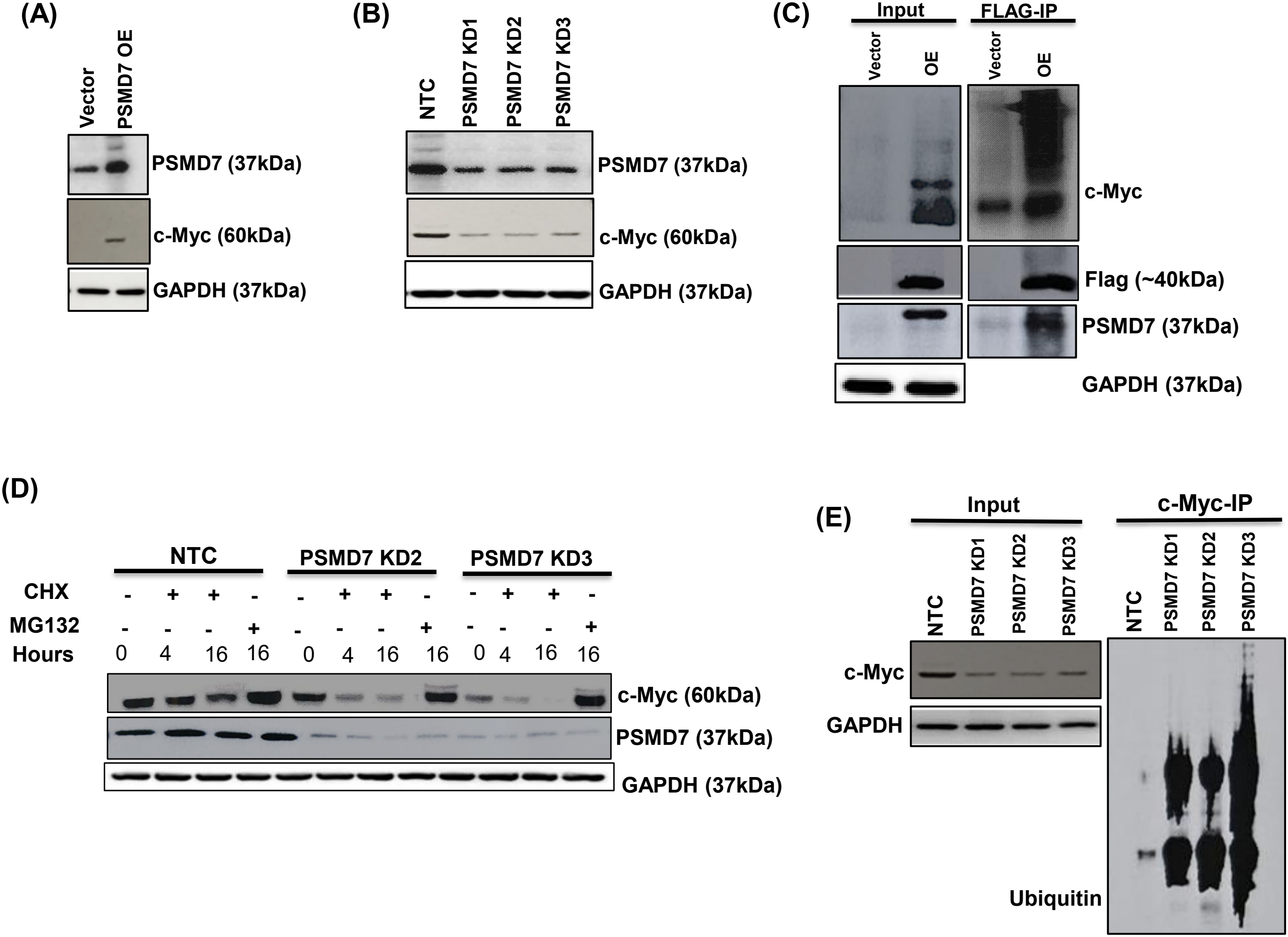
PSMD7 stabilizes c-Myc by modulating its ubiquitination and proteasomal degradation. **(A, B)** Western blot analysis of c-Myc protein levels in (A) PSMD7-overexpressing (OE) and (B) PSMD7-knockdown (KD) cells. **(C)** Co-immunoprecipitation analysis of PSMD7-associated proteins in PSMD7-OE cells. FLAG-tagged PSMD7 was immunoprecipitated using an anti-FLAG antibody, followed by immunoblotting for c-Myc and PSMD7. Input lysates were included to assess protein expression. **(D)** Analysis of c-Myc protein stability in NTC and PSMD7-KD cells following cycloheximide (CHX) treatment at the indicated time points, in the presence or absence of the proteasome inhibitor MG132 (10 µM). Protein levels were assessed by Western blotting. **(E)** Analysis of c-Myc ubiquitination in NTC and PSMD7-KD cells by immunoprecipitation using an anti-c-Myc antibody, followed by immunoblotting with an anti-ubiquitin antibody. GAPDH was used as a loading control for input samples.

To determine whether PSMD7 controls c-Myc stability, we performed cycloheximide chase assays. c-Myc declined faster in PSMD7-KD cells than in control cells, indicating a shorter half-life (Fig. 4D). Treatment with the proteasome inhibitor MG132 restored c-Myc levels in PSMD7-KD cells, indicating that c-Myc is lost through proteasomal degradation (Fig. 4D). Because PSMD7 is itself a proteasome subunit, MG132 could alter PSMD7 levels. However, PSMD7 protein expression was not changed after MG132 treatment (Fig.4D). Finally, we examined whether PSMD7 affects c-Myc ubiquitination. After c-Myc immunoprecipitation, ubiquitinated c-Myc was markedly more abundant in PSMD7-KD cells than in control cells (Fig. 4E). Together, these results suggest that PSMD7 associates with c-Myc and limits its ubiquitination and proteasomal degradation, thereby stabilizing it. PSMD7 is a proteasome lid subunit classified as a DUB family member, although its MPN domain is generally considered catalytically inactive.

We therefore examined expression of its lid partner PSMD14 in PSMD7-OE and -KD cells. PSMD14 levels did not change in either setting (Supplementary Fig. 4B and 4C). However, a contribution from PSMD14, the catalytically active DUB of the proteasome lid, cannot be ruled out.

### 5. The PSMD7-c-Myc axis drives hTERT expression and breast cancer cell growth

Having shown that PSMD7 stabilizes c-Myc, we next tested whether c-Myc mediates the effects of PSMD7 on hTERT expression and cell growth. Treating PSMD7-OE cells with the c-Myc inhibitor 10058-F4 (25 and 50 µM) reduced hTERT mRNA (Fig. 5A) and proliferation (Fig. 5B) at both 48 and 72 h. We then asked whether c-Myc acts through binding to the hTERT promoter (24). We mutated two E-box elements (Mut1 at −165 bp or Mut2 at +44 bp) in the hTERT promoter-reporter. Mutation of either E-box reduced hTERT promoter activity in PSMD7 overexpressing cells (Fig. 5C) indicating that these c-Myc-binding sites contribute to hTERT promoter activation. Conversely, restoring c-Myc expression in PSMD7-KD cells partially rescued the proliferation defect with all three gRNAs (Fig. 5D and 5E), and hTERT expression (Fig. 5F) indicating that c-Myc acts downstream of PSMD7 and regulates hTERT.

**Figure 5.**
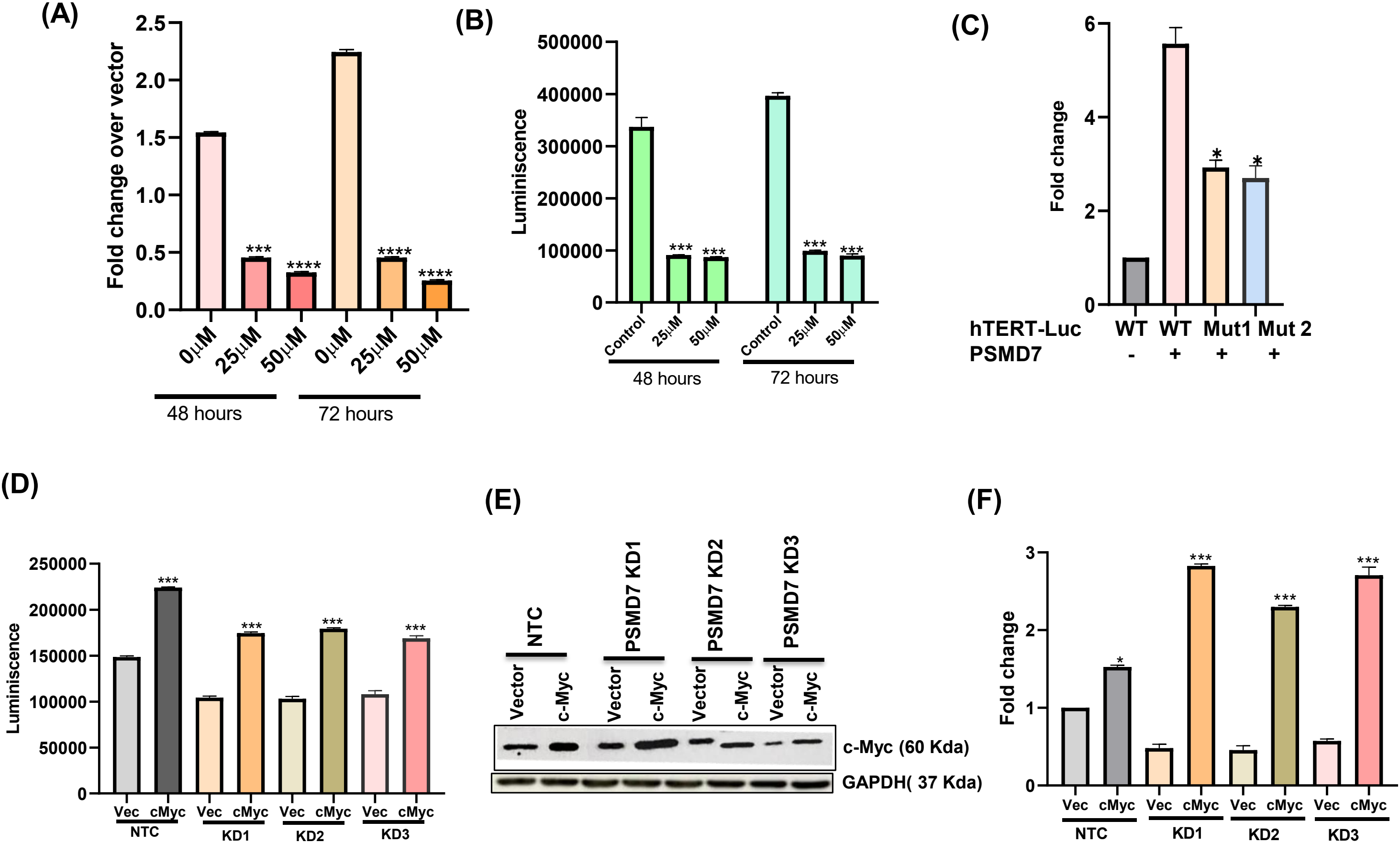
c-Myc mediates PSMD7-induced hTERT expression and cellular proliferation. **(A, B)** PSMD7-overexpressing cells were treated with the indicated concentrations of a c-Myc inhibitor for 48 and 72 h. (A) hTERT mRNA expression and (B) cellular proliferation were subsequently evaluated. **(C)** Luciferase reporter assay using wild-type (WT) and E-box-mutated hTERT promoter constructs (Mut1, −165 bp; Mut2, +44 bp) in PSMD7-overexpressing cells to assess the contribution of these regulatory elements to PSMD7-mediated hTERT promoter activation. **(D–F)** Rescue experiments in PSMD7-knockdown cells following transfection with a c-Myc expression plasmid. (D) Cellular proliferation, (E) c-Myc protein expression and (F) hTERT mRNA expression were evaluated following c-Myc overexpression. Data are presented as mean ± SEM from three independent biological replicates. Results are expressed relative to the corresponding control groups. Statistical significance: *p < 0.05, **p < 0.01, ***p < 0.001, ****p < 0.0001.

Together, these results indicate that PSMD7 promotes hTERT transcription and cell growth at least in part through c-Myc elements in the hTERT promoter.

### 6. PSMD7 depletion sensitizes breast cancer cells to doxorubicin

Several DUBs have been linked to chemoresistance through effects on cell survival, DNA damage repair, and drug response. Because PSMD7 promotes proliferation and invasiveness in breast cancer cells, we asked whether it also affects sensitivity to chemotherapy.

PSMD7-KD and NTC cells were treated with increasing concentrations of doxorubicin for 48 h, and IC₅₀ values were derived from the dose-response curves (Fig. 6A and 6B). NTC cells had an IC₅₀ of about 0.9 µM, whereas all three PSMD7-KD lines showed a three- to four-fold decrease in IC_50_ values. To test whether c-Myc contributes to this effect, we overexpressed c-Myc in PSMD7-KD cells. c-Myc restored the IC₅₀ values of KD1 and KD3 to levels close to the control (Fig. 6C and 6D), and KD2 showed a similar but non-significant trend, indicating that c-Myc partially mediates the effect of PSMD7 on drug response. Together, these results identify PSMD7 as a potential contributor to doxorubicin resistance, and suggest that targeting PSMD7 might enhance the efficacy of conventional chemotherapy.

**Figure 6.**
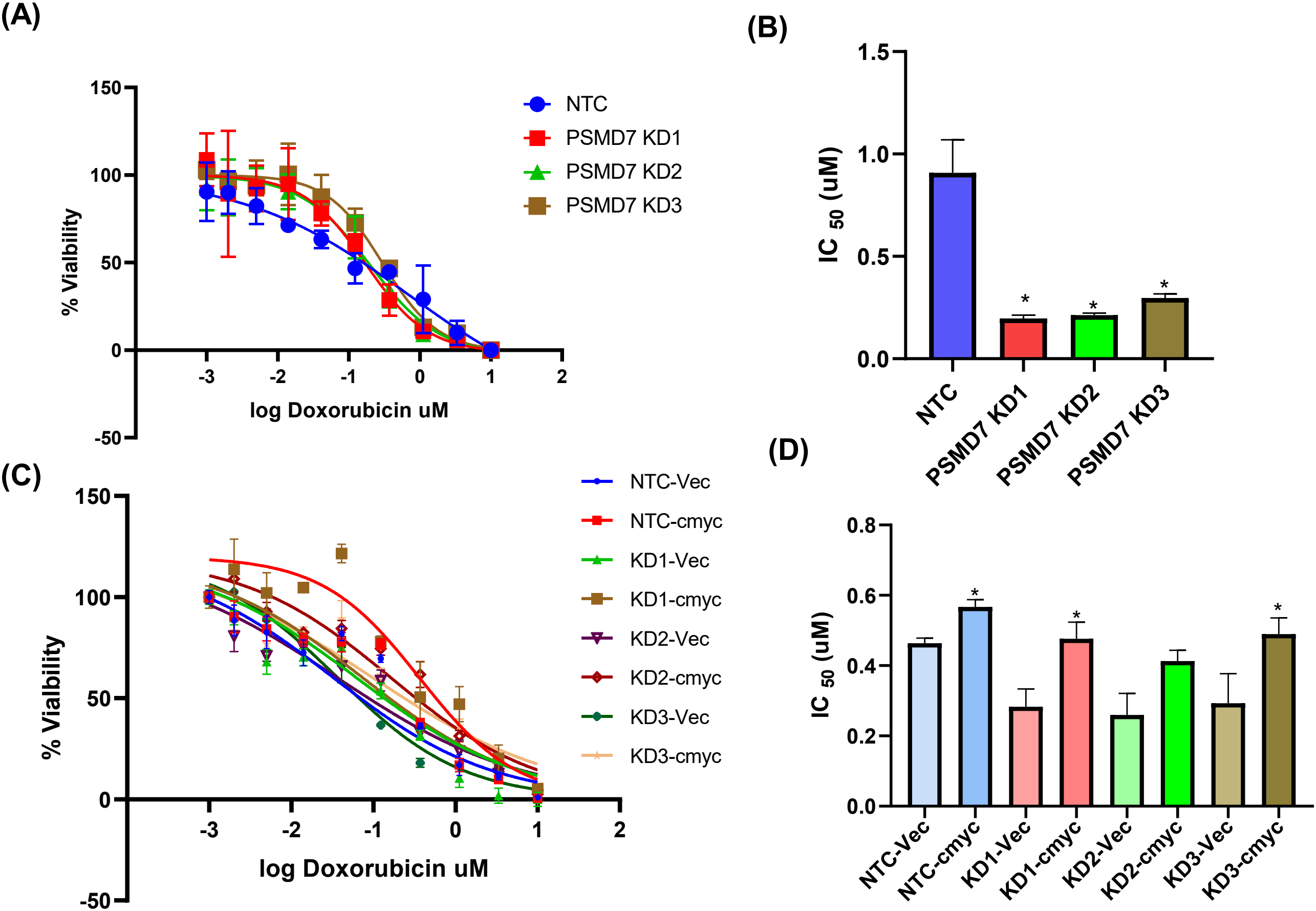
PSMD7 knockdown alters doxorubicin sensitivity in breast cancer cells. **(A)** Dose–response curves showing the percentage viability of PSMD7-knockdown cells (KD1– KD3) and NTC cells following treatment with increasing concentrations of doxorubicin for 48 h. **(B)** Corresponding IC₅₀ values calculated from the dose–response curves. **(C)** Dose–response curves showing the percentage viability of NTC and PSMD7-KD cells transfected with either an empty vector or a c-Myc expression plasmid, following treatment with increasing concentrations of doxorubicin for 48 h. **(D)** Corresponding IC₅₀ values calculated from the dose–response curves. Data are presented as mean ± SEM from three independent biological replicates. Cell viability is expressed as a percentage of the respective control. Statistical significance: *p < 0.05, **p < 0.01.

Overall, our data support the following working model (Fig. 7). PSMD7 interacts with c-Myc and limits its ubiquitination and proteasomal degradation. The stabilized c-Myc acts through E-box elements in the hTERT promoter, increasing hTERT transcription and telomerase activity, thereby contributing to proliferation, migration, invasion, and reduced drug sensitivity.

**Figure 7.**
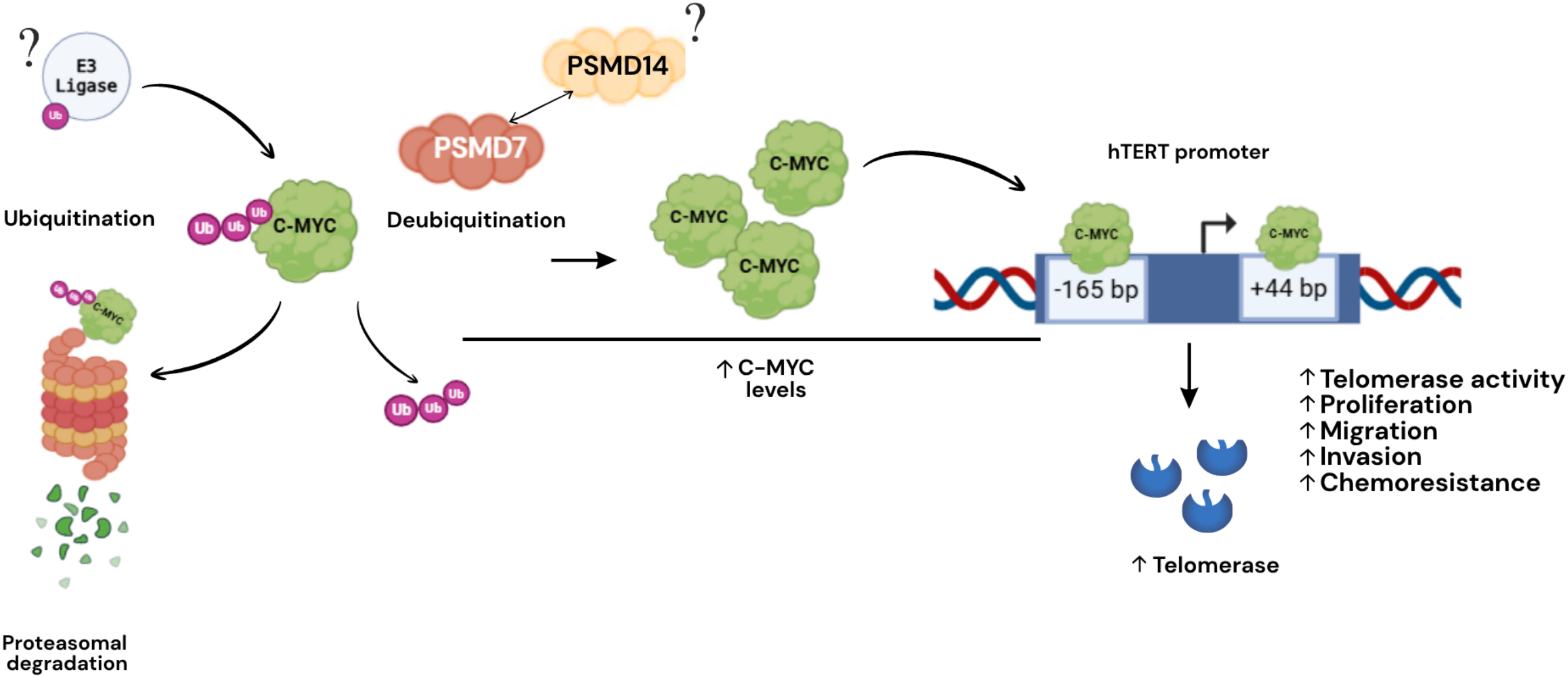
Proposed model of PSMD7-mediated regulation of telomerase activity through c-Myc in breast cancer. Under normal conditions, c-Myc undergoes ubiquitination by E3 ubiquitin ligases, facilitating its proteasomal degradation. Increased PSMD7 expression is proposed to promote c-Myc protein stability, potentially through modulation of its ubiquitination and proteasomal turnover, resulting in increased c-Myc abundance. Elevated c-Myc may enhance hTERT promoter activity through E-box regulatory elements at −165 bp and +44 bp, leading to increased hTERT expression and telomerase activity. These changes contribute to enhanced breast cancer cell proliferation, migration, invasion and doxorubicin resistance. The potential involvement of PSMD14 remain to be established. Question marks indicate proposed or experimentally unvalidated interactions. **(Created with BioRender)**

## Discussion

Telomerase reactivation is a hallmark of cancer that allows malignant cells to bypass replicative senescence. Although hTERT expression is the main determinant of telomerase activity, it is regulated at the transcriptional, translational, and post-translational levels. Ubiquitination has been implicated in the post-translational control of hTERT, but the role of deubiquitinating enzymes (DUBs) in telomerase regulation has received little attention. Here we identify PSMD7 as a positive regulator of hTERT expression and telomerase activity in breast cancer cells, and we propose a PSMD7-c-Myc-hTERT axis that supports proliferation, migration, invasion, and doxorubicin resistance.

DUBs are increasingly recognized as regulators of oncogenic protein stability. Our starting observation was that the pan-DUB inhibitor PR-619 reduced hTERT promoter activity and mRNA levels. Combining correlation analysis of TCGA-BRCA data, expression profiling, and a CRISPR-Cas9 knockdown screen, we narrowed the candidates to PSMD7, which was overexpressed in both breast cancer cell lines relative to MCF-10A and whose knockdown consistently reduced hTERT promoter activity with all three gRNAs. To our knowledge, a role for PSMD7 in telomerase regulation has not been reported previously. PSMD7 is a subunit of the 19S regulatory particle of the 26S proteasome and is dysregulated in several cancers, although its mechanisms of action remain poorly defined. In our model, PSMD7 overexpression increased hTERT expression, telomerase activity, proliferation, migration, and invasion, whereas its depletion had the opposite effects. These data support an oncogenic role for PSMD7 in breast cancer that may act, at least in part, through telomerase.

c-Myc stability is controlled by well-characterized ubiquitin machinery. The E3 ligases FBXW7, Skp2, and CHIP promote its degradation (25–27), whereas the DUBs USP28, USP36, USP37, and USP22 stabilize it (28–31). We identified c-Myc as a downstream mediator of PSMD7’s effect on hTERT. PSMD7 depletion lowered c-Myc protein levels, shortened its half-life, and increased its ubiquitination, and proteasome inhibition restored c-Myc levels. PSMD7 also co-immunoprecipitated with c-Myc. Functional experiments supported this link: inhibiting c-Myc reduced hTERT mRNA and proliferation in PSMD7-overexpressing cells, restoring c-Myc partially rescued the proliferation defect of PSMD7-knockdown cells, and mutating either E-box element reduced PSMD7-induced hTERT promoter activity. Other mechanisms, such as additional transcription factors or post-transcriptional regulation of hTERT, are also likely to contribute. Because c-Myc also controls growth, metabolism, and stemness, its stabilization by PSMD7 may have oncogenic effects beyond telomerase regulation. Notably, loss of a proteasome subunit would be expected to impair, rather than enhance, degradation of ubiquitinated substrates; the destabilization of c-Myc on PSMD7 depletion therefore points to a specific role for PSMD7 in protecting c-Myc.

PSMD7 depletion also increased sensitivity to doxorubicin, and c-Myc overexpression partially reversed this effect. This indicates that c-Myc contributes to the PSMD7-dependent drug response, in line with previous reports (32,33). Reduced hTERT expression and altered survival signaling may also contribute, since both c-Myc and telomerase have been linked to chemoresistance. Because c-Myc is difficult to target directly (34,35), inhibiting PSMD7 could offer an indirect way to lower c-Myc levels while also suppressing telomerase and improving chemosensitivity.

Several limitations of this study should be acknowledged. The functional studies were primarily performed in the MDA-MB-231 cell line, and further validation in additional breast cancer models, animal studies and clinical specimens would strengthen the findings. PSMD7 is a proteasome lid subunit with a catalytically inactive MPN domain, whereas PSMD14 is the catalytically active deubiquitinase of the proteasome lid. Thus, whether PSMD7 influences c-Myc ubiquitination directly or through PSMD14 or other associated DUBs remains to be investigated. Furthermore, the E3 ligase responsible for c-Myc ubiquitination in this context has not been identified. Finally, although the hTERT promoter reporter assays using E-box mutants suggest the involvement of c-Myc-responsive elements, direct binding of c-Myc to the hTERT promoter remains to be confirmed by ChIP analysis.

In conclusion, PSMD7 regulates hTERT expression and telomerase activity in breast cancer cells, at least in part by stabilizing c-Myc, and its depletion reduces proliferation, migration, invasion, and doxorubicin resistance. These findings add to our understanding of post-translational control of telomerase and suggest PSMD7 as a candidate therapeutic target in breast cancer.

## Acknowledgements

We thank Department of Biotechnology, Government of India for the financial support (DBT Ramalingaswami Re-entry fellowship; BT/RLF/Re-entry/37/2019) provided to Dr. Ekta Tripathi.

