## Supplementary methods, Figures and Tables for "PSMD7 Couples c-Myc Stabilization to Telomerase Activation in Breast Cancer"

### Identification of Deubiquitinases correlated with hTERT expression

RNA-seq data for breast invasive carcinoma (TCGA, PanCancer Atlas) were obtained from cBioPortal (https://www.cbioportal.org/). mRNA expression for *TERT* and a curated panel of 100 DUB genes were retrieved for all samples with available expression data. Spearman rank correlation coefficients ($\rho$) between *TERT* and each DUB were calculated using the cBioPortal Co-expression tool, and DUBs with $p < 0.05$ were considered significantly correlated. This analysis identified 12 DUBs significantly associated with *TERT* expression. Correlation analyses by PAM50 subtype were additionally performed using the Gene_Corr module of TIMER2.0

### PSMD7 expression across breast cancer subtypes

PSMD7 expression was analysed in the TCGA-BRCA cohort in relation to molecular subtype. Tumour samples were classified by PAM50 into Basal-like ($n = 197$), HER2-enriched ($n = 82$), Luminal A ($n = 571$) and Luminal B ($n = 209$) subtypes. PSMD7 expression across subtypes was visualised as boxplots. Differences in mean expression among the four subtypes were tested by one-way analysis of variance (ANOVA). A $P$ value $< 0.05$ was considered statistically significant. All analyses and visualisations were performed in R using the ggplot2 package.

### Correlation between PSMD7 and c-Myc expression

RNA-seq gene expression data for TCGA-BRCA were retrieved using the TCGAbiolinks R package. Expression values were expressed as transcripts per million (TPM) and log2-transformed as log2(TPM + 1). Only samples with expression values for both PSMD7 and MYC were retained for analysis. The association between PSMD7 and MYC expression was evaluated using Pearson’s correlation coefficient ($r$), and the corresponding $P$ value was calculated to assess the strength, direction and significance of the correlation. A $P$ value $< 0.05$ was considered statistically significant. Results were visualised as scatter plots with a linear regression line and its 95% confidence interval.

### Protein-protein interaction network analysis

Physical interaction data for PSMD7 were retrieved from the BioGRID database. To obtain a high-confidence network, only interactions supported by direct experimental evidence were retained, and genetic interactions and interactions based solely on computational prediction were excluded. The filtered network was imported into Cytoscape for visualisation and analysis. The network was laid out using the yFiles Organic Layout algorithm, and node and edge attributes were customised to aid interpretation of the experimentally supported PSMD7 interaction network.

### Protein-protein docking analysis

The three-dimensional structures of PSMD7 (Uniprot ID: P51665) and c-Myc (Uniprot ID: P01106) were retrieved from the alpha fold database. Protein-protein docking was performed with the MEGADOCK server to predict candidate binding conformations and interaction interfaces. MEGADOCK generated 10 candidate complexes (decoys), which were ranked by their predicted binding energy, calculated from Coulombic electrostatic interactions and atomic desolvation energy. The decoy with the lowest predicted binding energy was selected as the best-scoring PSMD7-c-Myc complex. This model was visualised in PyMol, and the interface residues and intermolecular contacts were analysed.

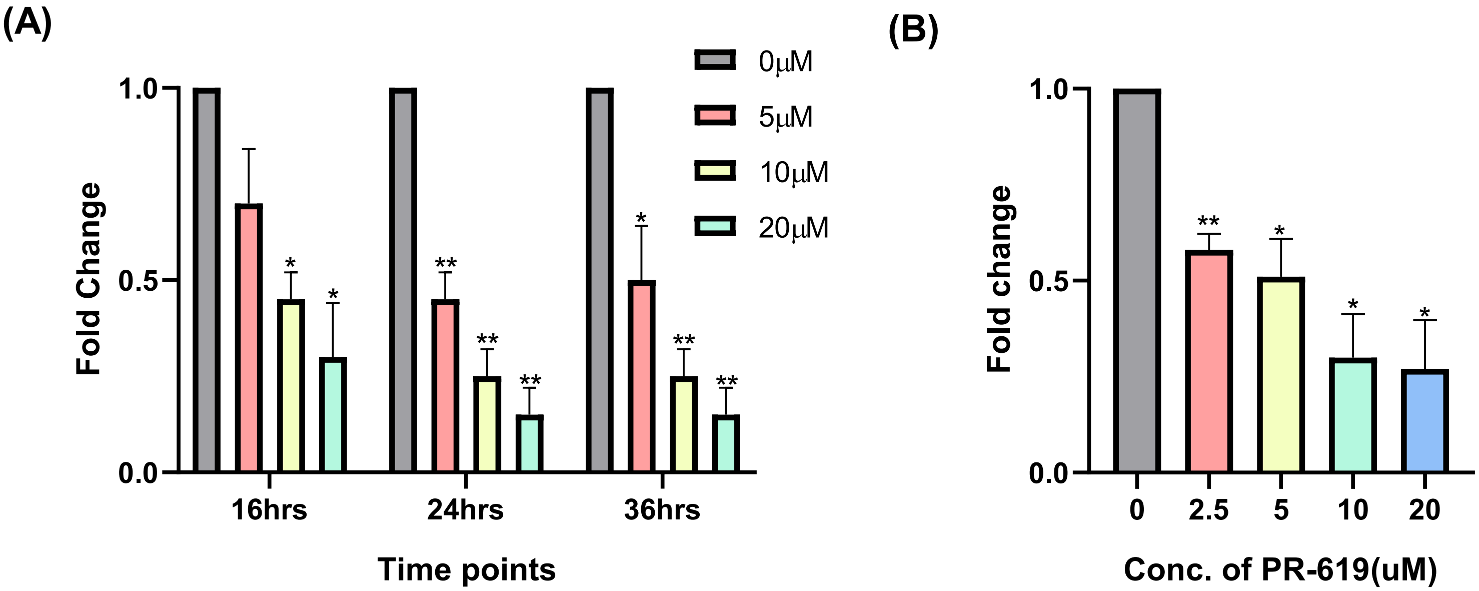


**Supplementary Figure 1. Effect of pharmacological inhibition of deubiquitinases on hTERT promoter activity and expression. (A)** MDA-MB-231 cells transfected with the hTERT promoter-luciferase reporter construct were treated with increasing concentrations of PR-619 (0, 5, 10 and 20 µM), a pan DUB inhibitor for 16, 24 and 36 h. Relative luciferase activity was measured using a dual-luciferase reporter assay. **(B)** qRT-PCR analysis of hTERT mRNA expression in MDA-MB-231 cells following treatment with increasing concentrations of PR-619 .

Results are expressed relative to the untreated control. Statistical significance: *$p < 0.05$, **$p < 0.01$.

**(A)**

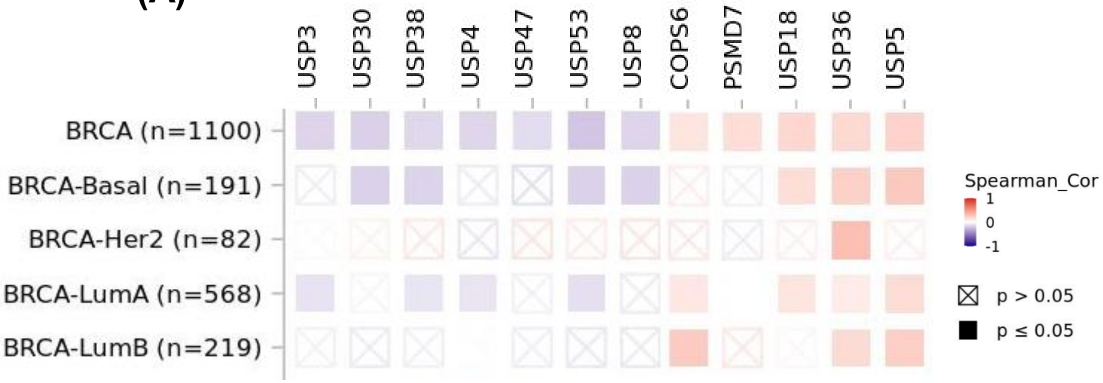

USP3
USP30
USP38
USP4
USP47
USP53
USP8
COPS6
PSMD7
USP18
USP36
USP5
BRCA (n=1100)
BRCA-Basal (n=191)
BRCA-Her2 (n=82)
BRCA-LumA (n=568)
BRCA-LumB (n=219)
Spearman_Cor
1
0
-1
p > 0.05
p ≤ 0.05


**(B)**

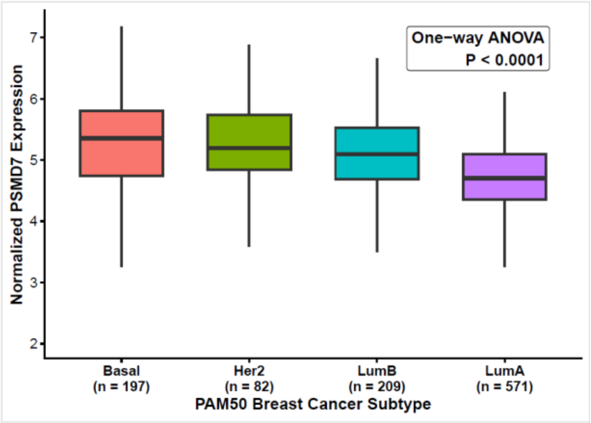

Normalized PSMD7 Expression
7
6
5
4
3
2
One−way ANOVA
P < 0.0001
Basal (n = 197)
Her2 (n = 82)
LumB (n = 209)
LumA (n = 571)
PAM50 Breast Cancer Subtype


**(C)**

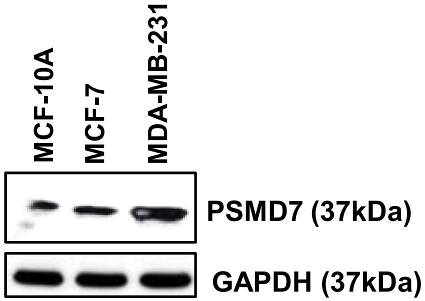

MCF-10A
MCF-7
MDA-MB-231
PSMD7 (37kDa)
GAPDH (37kDa)

**Supplementary Figure 2. Association of candidate DUB expression with hTERT and PSMD7 expression in breast cancer. (A)** Spearman correlation analysis between hTERT expression and the indicated DUBs in the overall TCGA-BRCA cohort and across PAM50 molecular subtypes (Basal, HER2-enriched, Luminal A and Luminal B), performed using the Gene_Corr module of TIMER2.0. Red and blue indicate positive and negative correlations, respectively. Crossed squares indicate correlations that are not statistically significant ($p > 0.05$). **(B)** PSMD7 mRNA expression across PAM50 breast cancer subtypes in TCGA-BRCA. Statistical significance was assessed using one-way ANOVA. Boxes represent the median and interquartile range, with whiskers indicating the data range. **(C)** Western blot analysis of PSMD7 protein expression in MCF-10A, MCF-7 and MDA-MB-231 cells. GAPDH was used as a loading control.

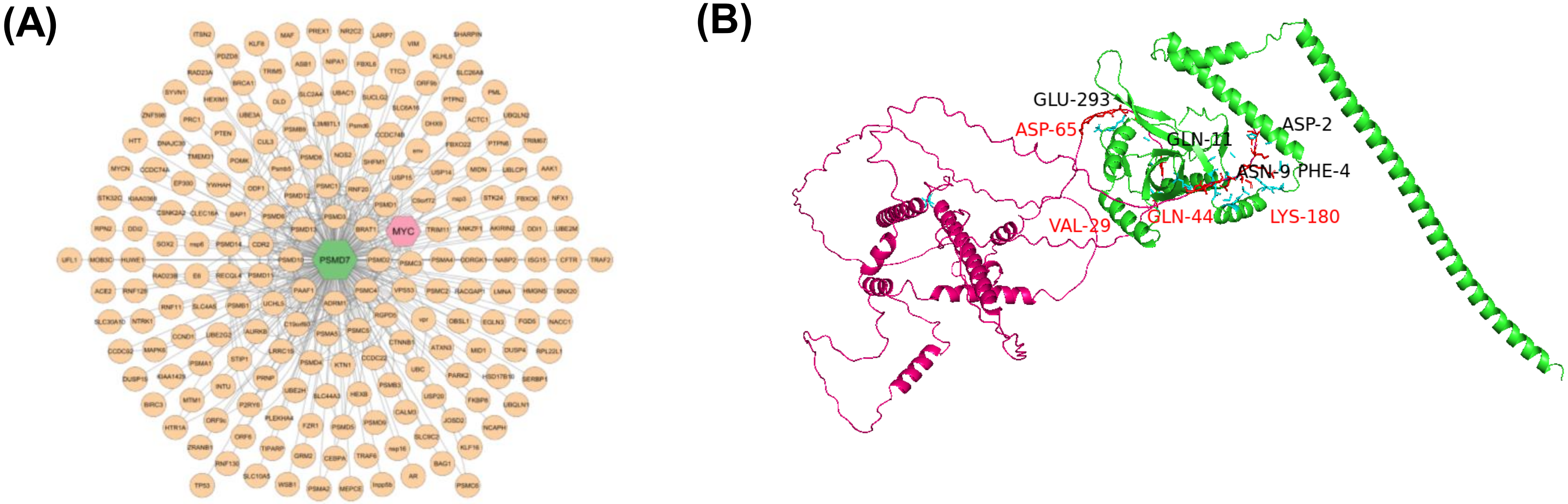



**Supplementary Figure 3. In silico analysis of the association between PSMD7 and MYC and prediction of their potential interaction. (A)** Protein–protein interaction network showing PSMD7-associated proteins retrieved from the BioGRID database. MYC is highlighted in pink and PSMD7 in green. **(B)** Predicted structural model of the PSMD7–MYC complex generated using MEGADOCK. PSMD7 and MYC are represented in green and pink, respectively. Predicted interface residues are labelled in black for PSMD7 and red for MYC.

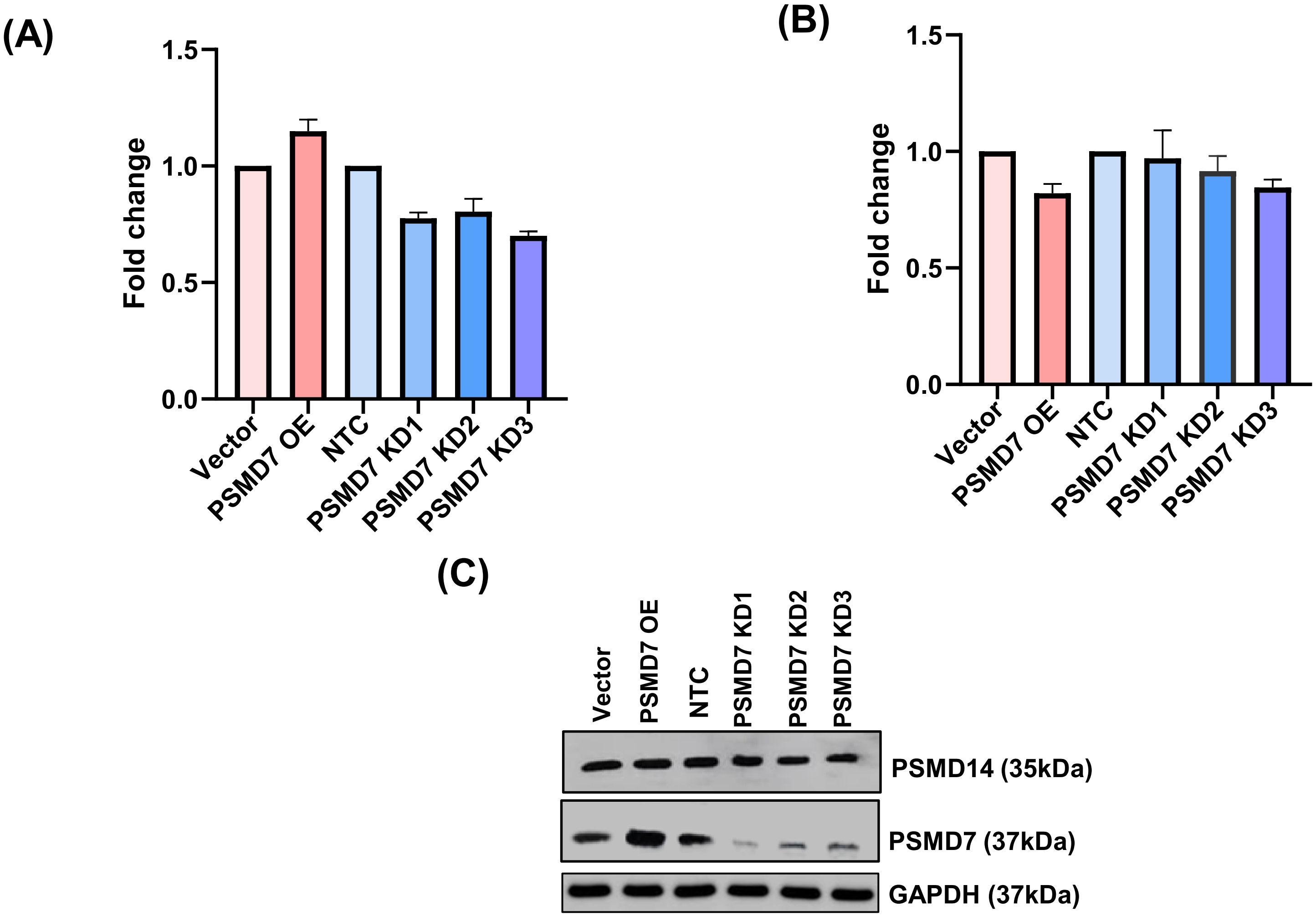


**Supplementary Figure 4. Analysis of c-MYC and PSMD14 expression following PSMD7 overexpression and knockdown. (A)** qRT-PCR analysis of c-Myc mRNA expression in PSMD7-overexpressing (OE) and knockdown (KD1–KD3) cells relative to the corresponding controls. **(B)** qRT-PCR analysis of PSMD14 mRNA expression in PSMD7-OE and PSMD7-KD cells. **(C)** Western blot analysis of PSMD14 and PSMD7 protein levels in PSMD7-OE and PSMD7-KD cells. GAPDH was used as a loading control.

### Supplementary Table 1: Primer sequences for Mutagenesis

| S.No | Name | Sequence (5’-3’) |
|---|---|---|
| 1 | hTERTSDM165For | CAGGACCGCGCTTCCTTTGTGGCGGAGGGACTG |
| 2 | hTERTSDM165Rev | CAGTCCCTCCGCCACAAAGGAAGCGCGGTCCTG |
| 3 | hTERTSDM44For | GCGTCCTGCTGCGCACAAAGGAAAGCTTGGTACCG |
| 4 | hTERTSDM44Rev | CGGTACCAAGCTTTCCTTTGTGCGCAGCAGGACGC |

### Supplementary Table 2: gRNA Sequences

| S.No | Name | Sequence (5’-3’) |
|---|---|---|
| 1 | USP3a For | CACCGGACTCAGCCAAGTTCCCCAA |
| 2 | USP3a Rev | AAACTTGGGGAACTTGGCTGAGTCC |
| 3 | USP3b For | CACCGCTACACTTGGAACTTCAGGG |
| 4 | USP3b Rev | AAACCCCTGAAGTTCCAAGTGTAGC |
| 5 | USP3c For | CACCGACTTGTTCAAGTGTCCACTG |
| 6 | USP3c Rev | AAACCAGTGGACACTTGAACAAGTC |
| 7 | USP4a For | CACCGGAAGCTATTCAACATCCCTG |
| 8 | USP4a Rev | AAACCAGGGATGTTGAATAGCTTCC |
| 9 | USP4b For | CACCGATGAGGACCACACTCCAACG |
| 10 | USP4b Rev | AAACCGTTGGAGTGTGGTCCTCATC |
| 11 | USP4c For | CACCGCTATGTATTGGTCCCTACCG |
| 12 | USP4c Rev | AAACCGGTAGGGACCAATACATAGC |
| 13 | USP5a For | CACCGGAGTCTACTTGCACCTCCGG |
| 14 | USP5a Rev | AAACCCGGAGGTGCAAGTAGACTCC |
| 15 | USP5b For | CACCGTGGAGATAGACATGAACCAG |
| 16 | USP5b Rev | AAACCTGGTTCATGTCTATCTCCAC |
| 17 | USP5c For | CACCGGTGACATGAGAGAGAACCTG |
| 18 | USP5c Rev | AAACCAGGTTCTCTCTCATGTCACC |
| 19 | USP8a For | CACCGGGTCTTTTAGTGAAGAACTG |
| 20 | USP8a Rev | AAACCAGTTCTTCACTAAAAGACCC |
| 21 | USP8b For | CACCGTAGACTTTTTGTGACATGTG |
| 22 | USP8b Rev | AAACCACATGTCACAAAAAGTCTAC |
| 23 | USP8c For | CACCGTAGCCTCCCTCTAAAACCAA |
| 24 | USP8c Rev | AAACTTGGTTTTAGAGGGAGGCTAC |
| 25 | USP18a For | CACCGACAGCCGGCAGAAAGCAGTG |
| 26 | USP18a Rev | AAACCACTGCTTTCTGCCGGCTGTC |
| 27 | USP18b For | CACCGAAGTGCTTCTGTGAGAACTG |
| 28 | USP18b Rev | AAACCAGTTCTCACAGAAGCACTTC |
| 29 | USP18c For | CACCGTCAGGTGTTCGTAATGAATG |

| | | |
|---|---|---|
| 30 | USP18c Rev | AAACCATTCATTACGAACACCTGAC |
| 31 | USP30a For | CACCGTCAAACAAATGTGTGACCCG |
| 32 | USP30a Rev | AAACCGGGTCACACATTTGTTTGAC |
| 33 | USP30b For | CACCGTAAGGATAAATACTGGTGTG |
| 34 | USP30b Rev | AAACCACACCAGTATTTATCCTTAC |
| 35 | USP30c For | CACCGTCGCTCATCTTCCAATGACG |
| 36 | USP30c Rev | AAACCGTCATTGGAAGATGAGCGAC |
| 37 | USP36a For | CACCGGTTGCTCAACCCCAAAACAG |
| 38 | USP36a Rev | AAACCTGTTTTGGGGTTGAGCAACC |
| 39 | USP36b For | CACCGGAGCACACGTATGAGAGCTG |
| 40 | USP36b Rev | AAACCAGCTCTCATACGTGTGCTCC |
| 41 | USP36c For | CACCGTGGCGAAGGCCTGGACAATG |
| 42 | USP36c Rev | AAACCATTGTCCAGGCCTTCGCCAC |
| 43 | USP38a For | CACCGATCCTGGACTACATTCACAA |
| 44 | USP38a Rev | AAACTTGTGAATGTAGTCCAGGATC |
| 45 | USP38b For | CACCGTGTTACGGATGGTGTGTGAG |
| 46 | USP38b Rev | AAACCTCACACACCATCCGTAACAC |
| 47 | USP38c For | CACCGAGAGCACCAGGTCTCACAAG |
| 48 | USP38c Rev | AAACCTTGTGAGACCTGGTGCTCTC |
| 49 | USP47a For | CACCGTGATCGAATGACATTTCCCG |
| 50 | USP47a Rev | AAACCGGGAAATGTCATTCGATCAC |
| 51 | USP47b For | CACCGGTAAGAAGAAGTGTGATGCA |
| 52 | USP47b Rev | AAACTGCATCACACTTCTTCTTACC |
| 53 | USP47c For | CACCGTTGTCACTGGTATGATCCAG |
| 54 | USP47c Rev | AAACCTGGATCATACCAGTGACAAC |
| 55 | USP53a For | CACCGAAATTCTTACGGAAACCTGG |
| 56 | USP53a Rev | AAACCCAGGTTTCCGTAAGAATTTC |
| 57 | USP53b For | CACCGTGTAGCAGATCATACCAACA |
| 58 | USP53b Rev | AAACTGTTGGTATGATCTGCTACAC |
| 59 | USP53c For | CACCGAAAGGCTTGTTAAATGAACC |
| 60 | USP53c Rev | AAACGGTTCATTTAACAAGCCTTTC |
| 61 | COPS6 a For | CACCGGACCTACACTCTGGCCACAG |
| 62 | COPS6 a Rev | AAACCTGTGGCCAGAGTGTAGGTCC |

| | | |
| --- | --- | --- |
| 63 | COPS6 b For | CACCGGGAATATTATTACACCAAGG |
| 64 | COPS6 b Rev | AAACCCTTGGTGTAATAATATTCCC |
| 65 | COPS6 c For | CACCGGCAGGAGGGCCGAAATATCG |
| 66 | COPS6 c Rev | AAACCGATATTTCGGCCCTCCTGCC |
| 67 | PSMD7 a For | CACCGGACCACGGAACGGATCAGCG |
| 68 | PSMD7 a Rev | AAACCGCTGATCCGTTCCGTGGTCC |
| 69 | PSMD7 b For | CACCGATAGTTGGCTGGTACCACAC |
| 70 | PSMD7 b Rev | AAACGTGTGGTACCAGCCAACTATC |
| 71 | PSMD7 c For | CACCGTACAGAAGCGTACATTTCAG |
| 72 | PSMD7 c Rev | AAACCTGAAATGTACGCTTCTGTAC |

### Supplementary Table 3: Primer Sequences for qPCR

| S.No | Name | Sequence (5’-3’) |
| --- | --- | --- |
| 1 | USP18 For | AACGTGCCCTTGTTTGTCCAA |
| 2 | USP18 Rev | GAGTCCTTCACCCGGATCGTA |
| 3 | USP5 For | ACAACCACGCTGTGGAGCAC |
| 4 | USP5 Rev | AGCATGTCGATGCCGAAGTGGG |
| 5 | USP36 For | AAGTGCTCCGTGTGCAAGAGCG |
| 6 | USP36 Rev | TGGATGGTGAAGCGCTTGCTGG |
| 7 | PSMD7 For | GCTGCCTACAGAAGCGTACAT |
| 8 | PSMD7 Rev | TCTCGTAACAAGTGTTCAACTCC |
| 9 | COPS6 For | CTCATCTTGGAGTACGTCAAGGC |
| 10 | COPS6 Rev | CATGGTGTTGCACGTTTTGGT |
| 11 | USP4 For | TAACGCTGCCACTGCCCTTG |
| 12 | USP4 Rev | TCTGCAGCAATGCCAGACAGCC |
| 13 | USP8 For | ACTGTCCTGCGCAATGAGCC |
| 14 | USP8 Rev | GCGTCTGGGCAGCAGGTTTAGAAG |
| 15 | USP47 For | TGTGGTTATGAGGGCTGGCG |
| 16 | USP47 Rev | GCCCTTCCGTGCATCACACTTC |
| 17 | USP3 For | ATGAATGCCATCCTTCAGTCAC |
| 18 | USP3 Rev | GGTGTGGTATGTCCGCCTT |
| 19 | USP30 For | GTCACCTCACCCTACATCCAA |
| 20 | USP30 Rev | TGTGGCGGCTGGAATACTTAG |
| 21 | USP38 For | GGCCAGAGTTCGAGTCCTTC |
| 22 | USP38 Rev | GACGGACAGCTCATAATCAGC |
| 23 | USP53 For | TGCACTCAGGCAGGTCATCAGC |
| 24 | USP53 Rev | ACACCTGTGTGACTGTGGCTCC |
| 25 | GAPDH For | GGAGCGAGATCCCTCCAAAAT |
| 26 | GAPDH Rev | GGCTGTTGTCATACTTCTCATGG |
| 27 | hTERT For | ATGCGACAGTTCGTGGCTCA |
| 28 | hTERT Rev | ATCCCCTGGCACTGGACGTA |
| 29 | TS | AATCCGTCGAGCAGAGTT |
| 30 | ACX | GCGCGGCTTACCCTTACCCTTACCCTAACC |
